# Proceed with Caution: The Risk of Trying to Derive Insights from Underpowered Proteomics Studies without Further Confirmation

**DOI:** 10.64898/2026.12.10.772938

**Authors:** Oliver K.O. Lindhorst, Dylan Nicholas Tabang, Arthur Viodé, Asher S. Hansen, Lise E. Nigrovic, Tue B. Bennike, Jonathan R. Krieger, Judith A. Steen, Hanno Steen

**Author notes:** Corresponding Author Dr. Hanno Steen, PhD, 320 Longwood Ave, Boston, MA 02115.

## Abstract

Small sample sizes can reduce statistical power and lead to unstable biomarker candidate selection and inflated effect estimates in discovery proteomics. We investigated the importance of sample size on the reproducibility of protein ranking in biomarker discovery studies, using a mass spectrometry-based serum proteomics dataset comprising 528 samples from cases and age- and sex-matched controls. We generated 100 random sets of five differently sized subcohorts with 13, 25, 50, 75, and 125 case-control pairs. Proteins were ranked by *p*-value according to the statistical evidence for differential abundance between cases and controls. The ten highest-ranking proteins in the complete dataset were defined as the ‘full cohort top ten’ and their rank stability and recovery were evaluated across the five different subcohort sizes. Smaller subcohorts showed substantially greater rank variability, with several ‘full cohort top ten’ proteins ranking below 750 in the smallest sets containing 13 case-control pairs, highlighting the risk of irreproducible findings in smaller datasets. Instead, subcohorts with 25 to 50 case-control pairs showed substantially more stable recovery of the ‘full cohort top ten’ proteins, thereby more accurately reflecting the complete dataset. These empirical findings agree with conventional sample size estimations and clearly demonstrate that small discovery cohorts can generate unstable results. This reminds us of the importance of adhering to the results of sample size calculations and statistical power estimations in LC/MS-based discovery proteomics studies given the previously unthought-of throughputs achievable with state-of-the-art technology and methodology.

## Introduction

Since its inception, LC/MS-based proteomics studies for biomarker discovery have been hampered by technological constraints. Reproducibly identifying proteins representative of a pathological state, aka biomarker candidates, necessitates quantification in large sample cohorts, a requirement that was not met by the limited throughput of conventional proteomics platforms (1). Thus, despite major advances in, and the widespread applicability of LC/MS-based proteomics, the large number of proposed protein biomarker candidates has yielded relatively few analytically validated biomarkers that have progressed to clinical implementation after their initial identification in discovery proteomics studies (2).

A ‘triangular’ framework is commonly applied to biomarker discovery (3). In this hypothesis-generating approach, an expansive list of biomarker candidates is identified in a small discovery cohort with successive, verification and validation experiments on cohorts of increasing sizes to narrow the number of protein candidates (4, 5). The discovery stage is a common source of errors in biomarker discovery as many protein candidates are identified, but very few proteins are being successfully validated in independent larger sample cohorts (5). One of the reasons for the low rate of validation is the irreproducible findings in small sample cohorts due to the ‘winner’s curse’ (6). The ‘winner’s curse’ is a phenomenon in which the effect sizes of initial biomarker discovery findings are systematically overestimated compared to their ‘true’ values as a large number of proteins is evaluated in a limited number of samples, thereby insufficiently reflecting the true sample variability (7–9). In such situations, proteins with the most extreme observed effect sizes, which are measured by chance due to a sampling bias, are preferentially selected as candidates. Subsequently, when quantifying the same proteins in an appropriately powered independent verification cohort, selected proteins regress towards their true effect size, which can be very different from what was observed in the small discovery cohort. Such discrepancy is often the cause for not being able to confirm the results of the discovery phase as also demonstrated in prior published *in silico* studies that have reported the importance of considering sample size in study design (10–12).

Since 2019, proteomics technologies and methodologies have evolved to enable the processing of large sample cohorts with hundreds to thousands of samples (13–15). Automated sample processing in combination with improved robustness of LC/MS system hardware and faster search algorithms, now allows continuous sample analysis for weeks at a time. Combined with drastic increases in sample throughputs in the 100 to 500 samples per day (SPD) range, cohorts of ∼1,000 samples can now be measured and processed within a week (16, 17). The new availability of high throughput compatible proteomics technology and methodology raises the question of how the current dearth of proteomics-discovered biomarkers in the clinic can be overcome.

These advances have contributed to the proposal of a ‘rectangular’ biomarker discovery and validation framework aimed at ensuring appropriate statistical power throughout the biomarker pipeline (18). Thus, we revisited the influence of sample size on biomarker candidate discovery to study and demonstrate the consequences of conducting discovery analyses in underpowered cohorts. To this end, we used data from an ongoing serum proteomics study of 528 samples comprising of 132 infectious disease cases and 396 age- and sex-matched controls. From this cohort, we generated 100 randomized sets at each of five sample sizes featuring 13, 25, 50, 75, and 125 case-control pairs. We then evaluated how the subcohort size affected the recovery of candidate biomarkers identified in the full analysis of all 528 samples, which we defined as the ‘full cohort top ten’ biomarker candidates. In addition, we investigated how the ‘full cohort top ten’ biomarkers fared in the smaller subcohorts.

## Methods

### Experimental Design

To investigate the effects of variable cohort size in biomarker discovery, we selected a serum proteomics dataset from an ongoing pediatric infectious disease study consisting of 132 sample cases age-/sex-matched to 396 symptomatic controls (n = 528, **Table 1**). All samples were collected upon review and approval of the Institutional Review Board (IRB) at Boston Children’s Hospital (IRB-P00015747). The experimental sets in this study were generated from the complete dataset with a randomizer used to generate 100 sets for each subcohort size of 13, 25, 50, 75, and 125 sample pairs. Across all samples, the SP3 protocol (described below) identified 1,213 unique genes in the neat serum (19). These same 1,213 proteins in each dataset (in addition to the complete dataset) were subject to a Student’s unpaired t-test to identify proteins that exhibit statistically significant differential expressions between the cases vs. controls. In the complete dataset, each protein was subsequently ranked according to p-value to identify ‘full cohort top ten’ biomarker candidates. The theoretical sample pairs required to conclude significance for each biomarker candidate was calculated using the pwr.t.test function in RStudio, assuming a statistical power of 0.8 and α = 5%.

**Table 1:** Infectious Disease Metadata Overview.

|  | **Symptomatic Controls** | **Cases** |
|---|---|---|
| **Samples (n)** | 396 | 132 |
| **Age (years) (average ± STDEV)** | 7 (± 4) | 8 (± 4) |
| **Sex (male/female)** | 276/120 | 92/40 |

### Sample Preparation

Neat serum samples were processed using the standard SP3 protocol (19). Briefly, serum samples were denatured using a solution of 8 M urea and 50 mM ammonium bicarbonate (ABC). Following denaturation, the proteins were reduced using dithiothreitol and alkylated with iodoacetamide. Samples were loaded on the magnetic beads using 100% ethanol and were subsequently centrifuged for 20 minutes. The beads were then washed three times with 80% ethanol in water. Proteins were digested for 2 hours at 37 °C using 100 μL of a trypsin solution containing in total 2.5 μg protease (Promega). Resulting tryptic peptide mixtures were stored at -80 °C before LC/MS analysis.

### DIA Sample Acquisition

Three microliters of tryptic peptides (∼200 ng) were loaded onto Evotips (EVOSEP) and analyzed using an EVOSEP ONE liquid chromatography (LC, EVOSEP) system connected to a timsTOF Pro mass spectrometer (Bruker Daltonics). The LC method was set to 100 SPD, and the mass spectrometer was operated in DIA-PASEF mode using a 2×12 variable window DIA-PASEF method created with pyDIAID (https://github.com/MannLabs/pydiAID). The window width was set at 50 m/z, resulting in a cycle time of 0.714 s. The other mass spectrometer parameters were set as follows: m/z range 400-1000, the mobility (1/K0) range was set to 0.63-1.35 Vs.cm2, and the TIMS accumulation and ramp time were set to 100 ms.

### LC/MS Data Search

DIA data were processed using DIA-NN 1.9.1. in the ‘robust LC (high precision)’ mode with retention time (RT)-dependent normalization enabled (20). MS2 and MS1 mass accuracies were set to 10 ppm. A spectral library containing 1,920 protein groups was used to analyze the samples, using the UniProtKB/Swiss-Prot human FASTA containing 20,418 proteins (downloaded February 16, 2024). These searches identified 11,813 peptides associated with 1,213 unique gene names.

### Statistical Analysis

All statistical analyses were performed in R (Version 4.5.1) using RStudio (Version 2026.8.2.200). To generate 100 sets per subcohort, 13 to 125 case samples were randomly selected with one of the three age- and sex-matched control samples then selected at random for each case-control sample pair. Participants could therefore occur in multiple independently generated sets, especially for the larger subcohorts.

Protein intensities were log2-transformed before statistical analysis. Proteins where a relative quantitation could not be determined, resulting in missing values, were not imputed. To identify biomarker candidates between the case and control groups, *p*-values were calculated using Student’s unpaired t-tests, corrected for multiple testing using Benjamini-Hochberg (BH). BH adjusted p-values < 0.05 were considered statistically significant. For the global pairwise comparisons (**Figure 2**), two sets of each subcohort size were selected and compared *p*-value intensity ranks using a Spearman correlation. For more detailed analysis (**Figure 3**), the *p*-value ranks of the ‘full cohort top ten’ were determined in each set per subcohort using a Student’s unpaired t-test. A single 13-pair sample set was randomly selected (**Figure 4**), and the top ten most differentially expressed proteins selected as an ‘underpowered cohort’ top ten. To calculate the estimated number of necessary sample pairs we elected to use the pwr package available in RStudio, one of the widely available and easily implemented options for sample size calculation (21).

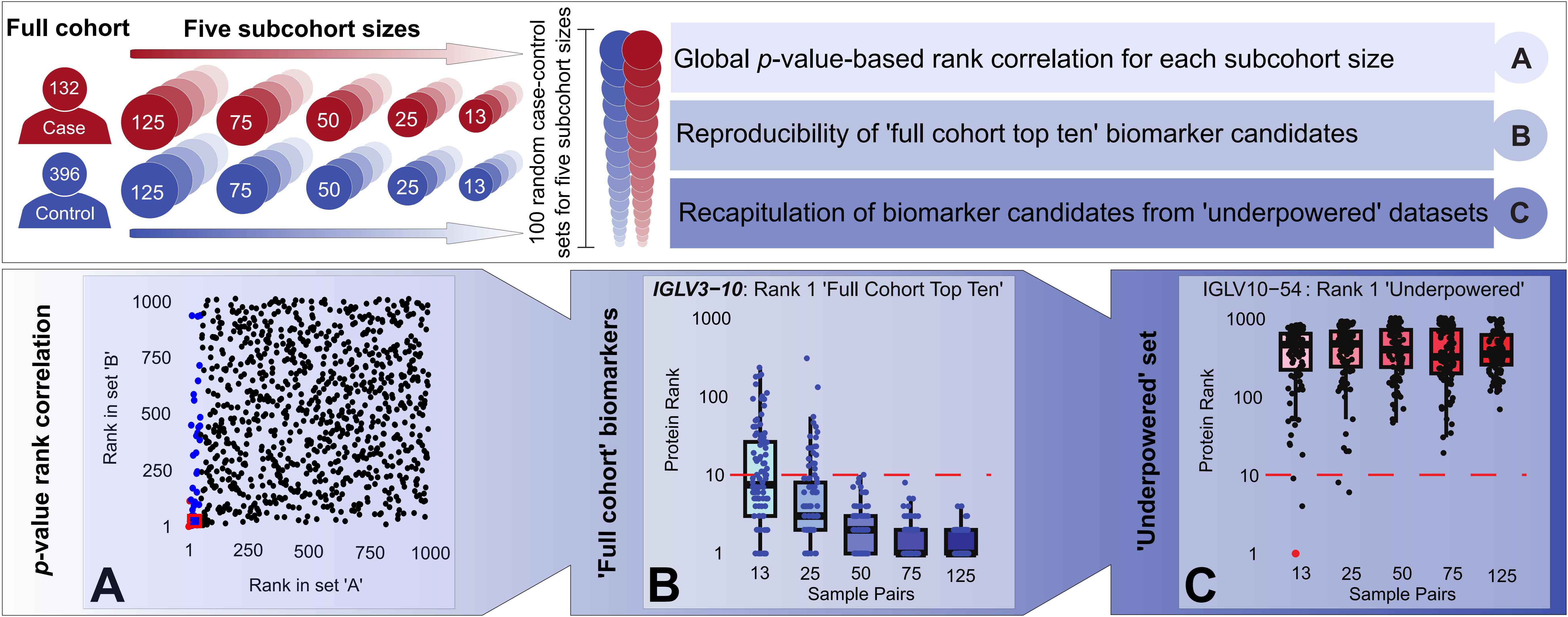

**Figure 1:**
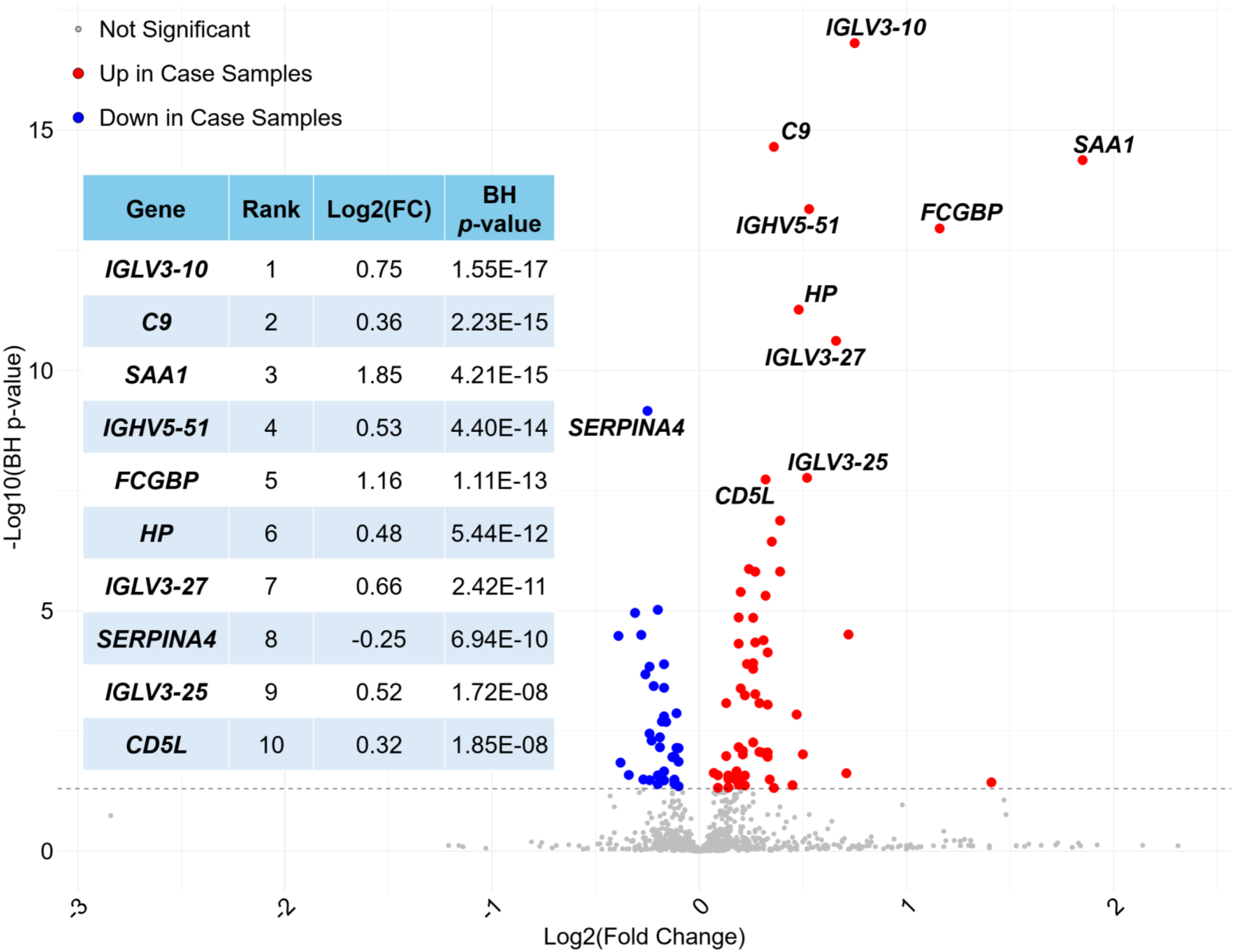
‘Full Cohort Top Ten’ Biomarker Discovery in the full cohort: Volcano plot of all 1,213 proteins, plotting fold change between cases and controls against their BH-adjusted p-value (unpaired Student’s t-test). The horizontal line indicates an adjusted *p*-value < 0.05. The top ten most significant proteins were selected as ‘full cohort top ten’ biomarker candidates. The left-hand side table displays the corresponding BH *p*-value for these ten proteins.

**Figure 2:**
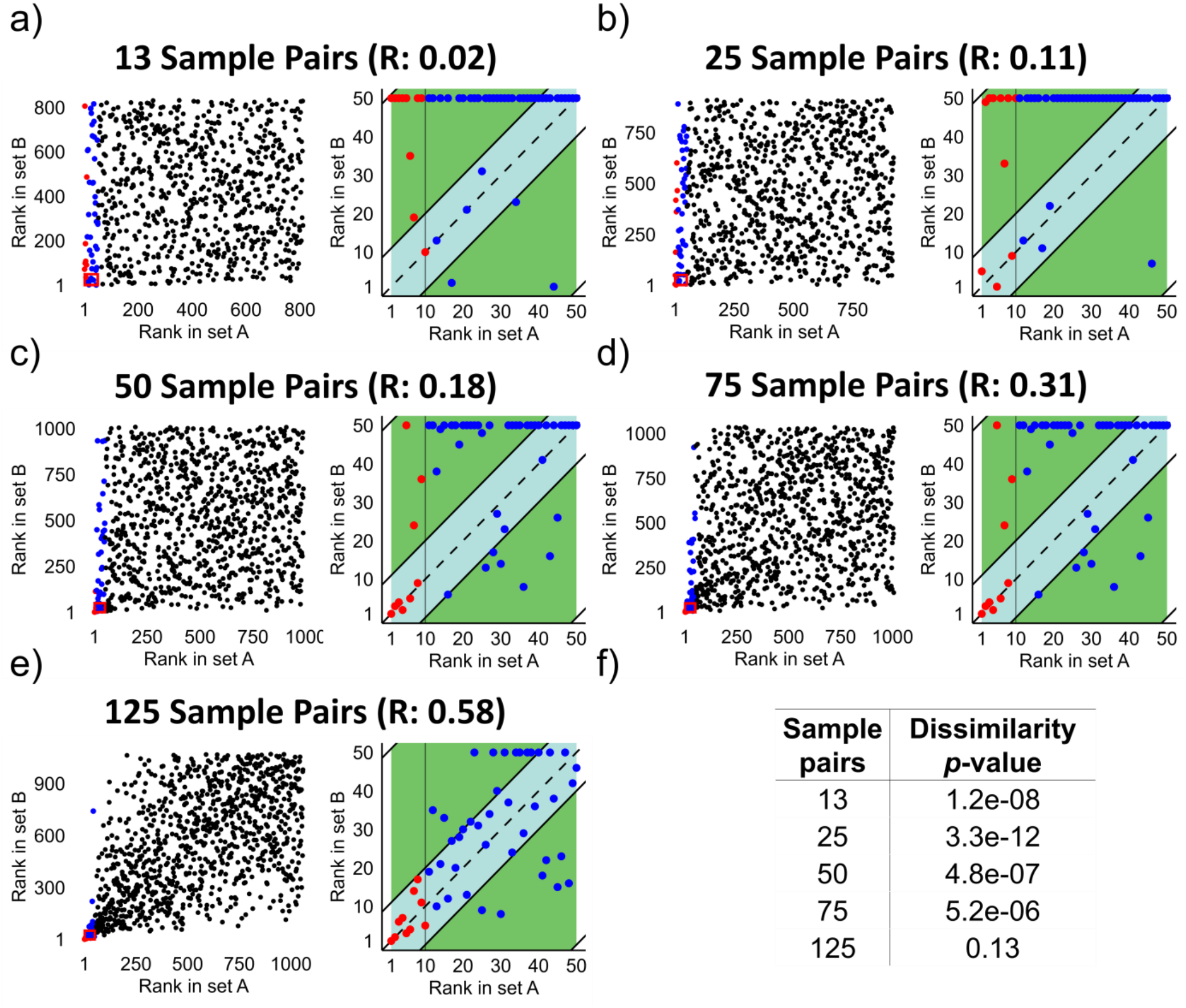
Reproducibility as a Function of Subcohort Size: Rank-correlation plot for (a) two randomly selected 13-sample pair sets (R: 0.02). The top ten ranking proteins of set ‘A’ are highlighted in red (with ranks 11-50 in blue) with the corresponding ranks in set ‘B’ magnified in the adjacent scatterplot. b-e) Rank-correlation plots for two randomly selected sets for 25 to 125 sample pair subcohorts, respectively, with a positive correlation between subcohort size and correlation coefficient. The magnified scatterplots include a light blue and dark green band to indicate ±10 and ±50 rank variance relative to set ‘A’, respectively. f) Table of the dissimilarity p-value derived from a joint linear hypothesis test to identify significant rank deviations between sets.

**Figure 3:**
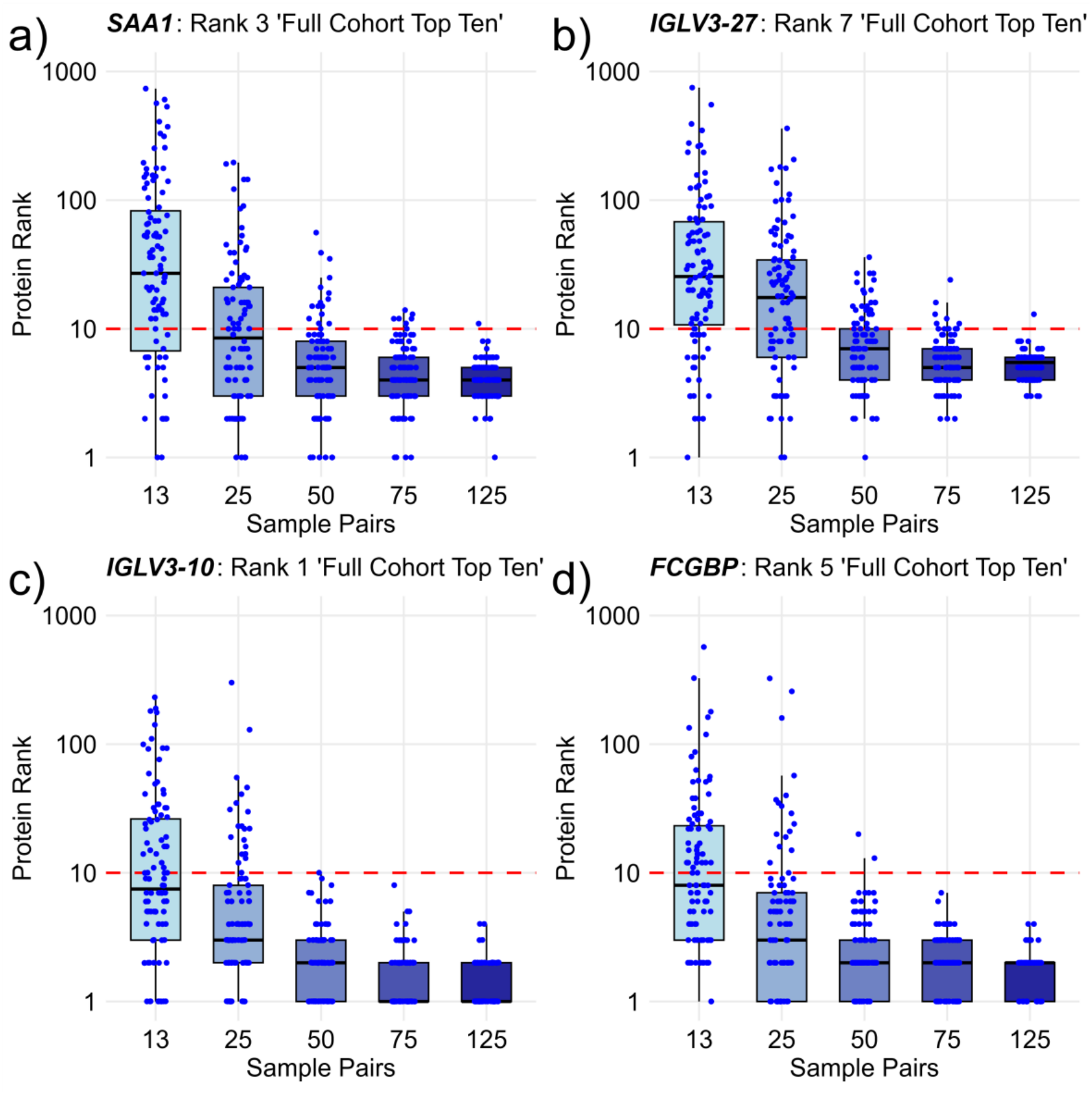
Effect of Subcohort Size on p-value Rank on ‘Full Cohort Top Ten’ Biomarker Candidate: Box-whisker plot of the p-value ranks of four ‘full cohort top ten’ biomarker candidates in a 100 sets of five subcohort sizes (13, 25, 50, 75, and 125 sample pairs). The proteins displayed: ***SAA1*** (rank 3) (a), ***IGLV3-27*** (rank 7) (b), ***IGLV3-10*** (rank 1) (c), and ***FCGBP*** (rank 5) (d) were four of the ten most differently expressed proteins in a serum proteomics dataset (n = 528).

**Figure 4:**
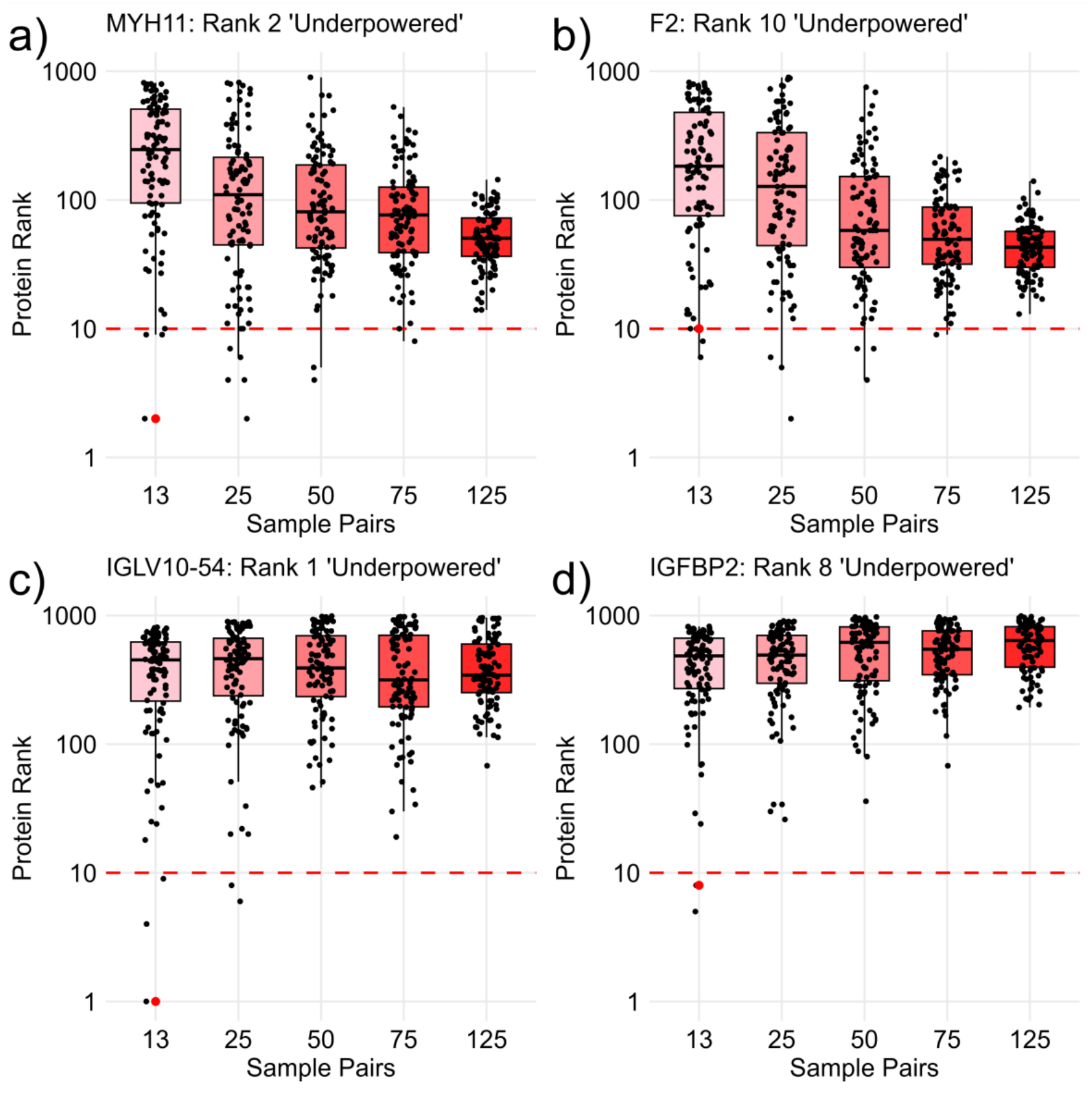
Rank Reproducibility of Biomarker Candidates Identified in a 13 Sample Pair Set ‘Underpowered Cohort’: Box-whisker plot of the *p*-value ranks of four ‘underpowered cohort’ biomarker candidates in a 100 sets of five subcohort sizes (13, 25, 50, 75, and 125 sample pairs) The proteins displayed: MYH11 (rank 2) (a), F2 (rank 10) (b), IGLV10-54 (rank 1) (c), and IGFBP2 (rank 8) (d) were four of the ‘underpowered cohort’ top ten most differentially expressed proteins in a 13-sample pair serum proteomics dataset (n = 26). A red point indicates the rank in the selected 13-sample pair set.

## Results and Discussion

### Cohort Description and Defining the ‘Full Cohort Top Ten’

To investigate the impact of sample size in biomarker discovery, we employed an ongoing infectious disease serum proteomics study comprising 528 samples from a 1:3 distribution of 132 cases and 396 age- and sex-matched controls (**Table 1**).

The neat serum samples were processed using the well-established SP3 method (19), resulting in 11,813 peptides associated with 1,213 unique gene names, aka unique proteins. The volcano plot shown in **Figure 1** is based on the BH-adjusted *p*-value for all proteins using all samples to emphasize that the dataset featured proteins with significant differences between cases and controls. The top ten significant proteins were considered ‘full cohort top ten’ biomarker candidates (**Figure 1**) – to simplify the identification of these ‘full cohort top ten’ biomarker candidates, their names are displayed in bold/italicized font throughout the text, figures, and figure legends.

### Sample Size and Global Protein-ranking Stability

To evaluate the relationship between subcohort size and the stability of the protein ranking, we performed a global ranking analysis within the subcohorts. We examined five subcohort sizes: 13, 25, 50, 75, and 125 case-control pairs, i.e. 26, 50, 100, 150 and 250 samples in total, representing common sample types in proteomics studies. For each subcohort size, we randomly generated 100 sets with age- and sex-matched case–control pairs, resulting in 500 sets in total.

As an initial pairwise comparison, two subcohorts, henceforth termed ‘A’ and ‘B’, were randomly selected for each subcohort size. We then compared the p-value-based rankings of all 1,213 proteins which were found significant in the full cohort analysis between the two subcohorts (**Figure 2a-e**). The similarity between rankings increased with subcohort size, and the Spearman correlation coefficients of the ranks were low 0.02 (n = 13 pairs) and 0.11 (n = 25 pairs) for subcohorts with less than 25 case-control pairs. This indicates a weak overall stability in protein ranking with sample sizes used in many studies (2x 25 samples). The coefficients increased to 0.18 (n = 50 pairs), 0.31 (n = 75 pairs), and 0.58 (n = 125 pairs) with increasing subcohort size, respectively. Thus, protein rankings obtained from independently generated sets of the same cohort became more similar as the subcohort size increased.

As biomarker discovery aims to identify a shortlist of biomarker candidates for verification, we also analyzed the correlation coefficient between the top 50 and top 10 proteins within these datasets (**Figure 2a-e** blue and red, respectively; righthand side panel). To compare the reproducibility of the top 50 proteins in set ‘A’ in set ‘B’ (shown in the green righthand side panel), we investigated the deviation from the expected diagonal with the slope of 1 as perfect matches between the two selected sets would fall onto this diagonal. Among the smaller 13 and 25 sample pair subcohorts, in the top ten just ∼10% of the proteins fall within a rank deviation of max ±10 (light blue area), and only ∼15% of the proteins fall within a rank deviation of ±50. This demonstrates that, in these subcohorts, most proteins do not come close to replicating the rank observed in set ‘A’. We further evaluated the deviation from the expected diagonal by linearly regressing the ranks of the top 50 proteins from the selected sets and applying a joint linear hypothesis test to assess dissimilarities. Ultimately, all but the largest 125 sample pair subcohort showed statistically highly significant deviations among the ranks of the top 50 proteins between our two randomly selected sets (**Figure 2f**), highlighting the dissimilarity between the ranks of the top 50 proteins.

### Protein Rank Instability in Small Sample Cohorts

Having observed that the stability of the overall protein-significance rank increased with subcohort size, we next examined the rank stability using the ‘full cohort top ten’ proteins. In each of the five subcohort sizes, across the 100 randomized sets we summarized the rank distributions of each protein (**Figure 3** and **Figure S1**). All ‘full cohort top ten’ proteins displayed an inverse relationship with average rank and rank deviation compared to subcohort size (**Table 2**). The subcohort with 13 sample pairs showed massive deviations from the ‘full cohort top ten’ ranks. For example, ***SAA1*** ranks as the 3^rd^ most significant protein in the complete dataset. However, in the 100 sets with 13 sample pairs ***SAA1*** ranks between 1 and 737 (average rank of 87) and was only among the top ten most significant proteins in 29% of the 100 sets (**Figure 3a**). The poor recapitulation of ***SAA1*** and other ‘full cohort top ten’ biomarker candidates in the smaller 13-sample pair sets is representative of the increased sampling variation characteristic of smaller datasets, with 13 samples pairs/26 samples or less.

**Table 2:** Average Rank of the ‘Full Cohort Top Ten’ Biomarker Candidates in Variable Subcohort Sizes.

|  |  |  | **Average Subcohort Rank** |  |  |  |  |
| **Gene** | **CD** | **‘Full Cohort’ Rank** | **13** | **25** | **50** | **75** | **125** |
|---|---|---|---|---|---|---|---|
| ***IGLV3-10*** | 1.11 | 1 | 26 (± 44) | 11 (± 33) | 2 (± 2) | 2 (± 1) | 1 (± 1) |
| ***C9*** | 0.79 | 2 | 67 (± 106) | 22 (± 40) | 6 (± 4) | 5 (± 2) | 5 (± 1) |
| ***SAA1*** | 0.84 | 3 | 87 (± 137) | 21 (± 37) | 7 (± 8) | 5 (± 3) | 4 (± 2) |
| ***IGHV5-51*** | 0.90 | 4 | 58 (± 85) | 23 (± 41) | 6 (± 5) | 4 (± 2) | 4 (± 2) |
| ***FCGBP*** | 1.33 | 5 | 29 (± 70) | 14 (± 44) | 3 (± 3) | 2 (± 1) | 2 (± 1) |
| ***HP*** | 0.63 | 6 | 111 (± 157) | 50 (± 92) | 17 (± 17) | 11 (± 6) | 9 (± 2) |
| ***IGLV3-27*** | 0.88 | 7 | 66 (± 114) | 34 (± 53) | 8 (± 7) | 6 (± 3) | 5 (± 1) |
| ***SERPINA4*** | 0.65 | 8 | 107 (± 153) | 60 (± 70) | 19 (± 26) | 12 (± 9) | 10 (± 3) |
| ***IGLV3-25*** | 0.72 | 9 | 136 (± 186) | 79 (± 116) | 21 (± 24) | 13 (± 7) | 9 (± 3) |
| ***CD5L*** | 0.66 | 10 | 146 (± 181) | 91 (± 158) | 29 (± 60) | 14 (± 9) | 10 (± 4) |

Deviations from the ‘full cohort top ten’ seen in the 13-sample pair sets are somewhat mitigated with an increase to 25 sample pairs. In this analysis, ***SAA1*** was found within the top ten in 57 of 100 sets (with the range improving to between 1 and 191 (average rank of 21)). Subsequent increases to 50 sample pairs or greater, the frequency of finding ***SAA1*** in the top ten most significant proteins, from 91% (n = 50 pairs) to 99% (n = 125 pairs), respectively. Similar trends are also observed for ***IGLV3-27***, the 7th ranked ‘full cohort top ten’ protein (**Figure 3b**) which in the smallest 13-sample pair sets ranged from 1 to 750 (average rank of 66).

Noteworthy, we observed a correlation between the observed Cohen’s d (CD) effect size (a standardized measure of the difference between two groups means expressed in units of their pooled standard deviation) (22, 23),and the observed rank spread in the smallest subcohort size: ***SAA1*** and ***IGLV3-27*** are associated with CDs of 0.84 and 0.88, respectively. ***IGLV3-10*** and ***FCGBP***, the 1^st^- and 5^th^-ranked protein in the ‘full cohort top ten’ (**Figure 3c-d**), show bigger CD effect sizes of 1.11 and 1.33, respectively, which result in tighter rank distributions: both proteins ranked within the top 100 proteins for >90% of the evaluated 13-sample pair sets (**Table 2**). Similarly, in more than half of the sets they ranked within the top ten (59 and 54%, respectively).

These observations demonstrate the interplay between sample size, statistical power, and effect size/CD (**Table 2**) wherein larger effect sizes inversely correlate with the number of sample pairs necessary to conclude differential expression is significant between sample groups. ***SAA1*** (**Figure 3a**) and ***IGLV3-27*** (**Figure 3b**) with CD values of 0.84 and 0.88, respectively, needed 50 sample pairs to show consistent ranking amongst the top ten proteins. In contrast, ***IGLV3-10*** (**Figure 3c**) and ***FCGBP*** (**Figure 3d**) with larger CDs of 1.11 and 1.33, respectively needed only 25 sample pairs within the top ten ∼80% of the time, i.e., a smaller sample cohort. Irrespective of the different CDs of our ‘full cohort top ten’ markers, with 50 or more sample pairs, all ‘full cohort top ten’ biomarker candidates were on average reproducibly detected in the top ten. In other words, for reliable detection of all ‘full cohort top ten’ biomarker candidates amongst the top ten proteins, cohorts of 50 or more samples pairs are needed in this study.

### Small Subcohort Sizes Increase the Risk of False Positives

To further investigate the impact of cohort size and the reproducibility of biomarker discovery, we selected one random 13-sample pair set for an inverse rank analysis (**Figure 4**, **Table 3**). For this analysis, the ten top ranking proteins were selected as an illustrative 13-sample pair set of candidate proteins to assess how those underpowered cohort proteins performed in the large subcohorts (**Table 3**). Comparing this ‘underpowered cohort’ top ten list with the ‘full cohort top ten’ list (**Figure 1**), it is immediately apparent that the ‘underpowered cohort’ proteins poorly recapitulate the ‘full cohort top ten’: ***SAA1*** is the only protein common to both lists. As with our initial rank analysis (**Figure 3**), the *p*-value derived ranks of each of the top ten ‘underpowered cohort’ proteins were plotted for all sets with the varying cohort sizes (**Figure 4** and **Figure S2**). To differentiate ‘underpowered cohort’ from the ‘full cohort top ten’ proteins, the former are displayed in normal font (**Table 3**).

**Table 3:** Average Rank of Ten ‘Underpowered Cohort’ Biomarker Candidates in Variable Subcohort Sizes:

|  |  | **Average Subcohort Rank** |  |  |  |  |
| **Gene** | **‘Full Cohort’ Rank** | **13** | **25** | **50** | **75** | **125** |
|---|---|---|---|---|---|---|
| IGLV10-54 | 1 (299) | 425 (±240) | 465 (±264) | 468 (±283) | 441 (±302) | 445 (±263) |
| MYH11 | 2 (44) | 309 (±241) | 182 (±209) | 137 (±151) | 106 (±98) | 56 (±27) |
| PIGR | 3 (47) | 277 (±247) | 277 (±253) | 151 (±171) | 114 (±106) | 68 (±41) |
| STOM | 4 (71) | 360 (±247) | 308 (±263) | 213 (±209) | 170 (±185) | 94 (±55) |
| CFHR2 | 5 (29) | 253 (±207) | 195 (±207) | 79 (±115) | 41 (±26) | 30 (±12) |
| ***SAA1*** | 6 (3) | 83 (±137) | 21 (±37) | 7 (±8) | 5 (±3) | 4 (±2) |
| BTK | 7 (72) | 282 (±235) | 300 (±225) | 237 (±222) | 177 (±181) | 97 (±53) |
| IGFBP2 | 8 (623) | 458 (±232) | 495 (±245) | 570 (±275) | 563 (±244) | 656 (±251) |
| CALR | 9 (211) | 388 (±221) | 426 (±265) | 416 (±237) | 399 (±245) | 304 (±162) |
| F2 | 10 (43) | 277 (±249) | 216 (±226) | 114 (±138) | 66 (±48) | 46 (±22) |

As described, ***SAA1*** was the only ‘full cohort top ten’ biomarker candidate to also appear in the ‘underpowered cohort’ top ten (**Figure 3a**). ***SAA1*** reliably ranked within the top ten most significant proteins for all sets with 50 or more sample pairs. However, the recapitulation was lower in the smaller subcohorts (57% and 29%, with 25 and 13 sample pairs, respectively) (**Table 3**). Similar to ***SAA1***, six additional proteins in the ‘underpowered cohort’ (MYH11 (**Figure 4a**), F2 (**Figure 4b**), PIGR (**Figure S2a**), STOM (**Figure S2b**), CFHR2 (**Figure S2c**), and BTK (**Figure S2d**)) show this inverse relationship with average rank and rank deviation compared to subcohort size as these six other proteins consistently ranked in the top 100 of the complete cohort. The other three ‘underpowered cohort’ proteins (IGLV10-54 (**Figure 4c**), IGFBP2 (**Figure 4d**), and CALR (**Figure S2e**)) did not show the above-described inverse relationship. All three proteins failed to rank within the top 100 of the 125 sample pair sets, indicating complete irreproducibility of the results seen in our selected 13 sample pair set. These results show that it is possible but by no means guaranteed to identify proteins in small cohorts that can be recapitulated in larger sample cohorts, ranking, e.g., within the top 100 of the latter: i) only a single protein from the ‘full cohort top ten’ biomarker candidates, namely ***SAA1***, was detected in the 13 sample pairs top ten differently abundant proteins; ii) 60% of the proteins are amongst the top 100 (but not top 10) proteins in the complete dataset; and iii) 3 out of the top ten proteins gave rise to irreproducible results by identifying protein candidates without any relevance for the question at hand (e.g., IGLV10-54, IGFBP2, and CALR). In short, this analysis indicates that the likelihood of identifying robust and reproducible biomarkers is limited in underpowered cohorts.

### Winner’s Curse and Regression to the Mean

As demonstrated, statistically significant findings can be identified even in the smallest cohorts with only 13 sample pairs (**Figure 4**). These proteins, e.g., F2 (**Figure 4b**) and IGLV10-54 (**Figure 4c**), would be considered biomarkers candidates in such discovery study which emphasizes the identification of proteins with significant *p*-values. However, without verification in a larger sample cohort, it is not possible to confidently identify proteins that accurately reflect the ‘full cohort top ten’. In this context it is interesting to note that the observed fold change average across the hundred 13-sample pair sets reflects the fold change observed in the complete dataset, albeit with a much larger variance (**Figure 5**).

**Figure 5:**
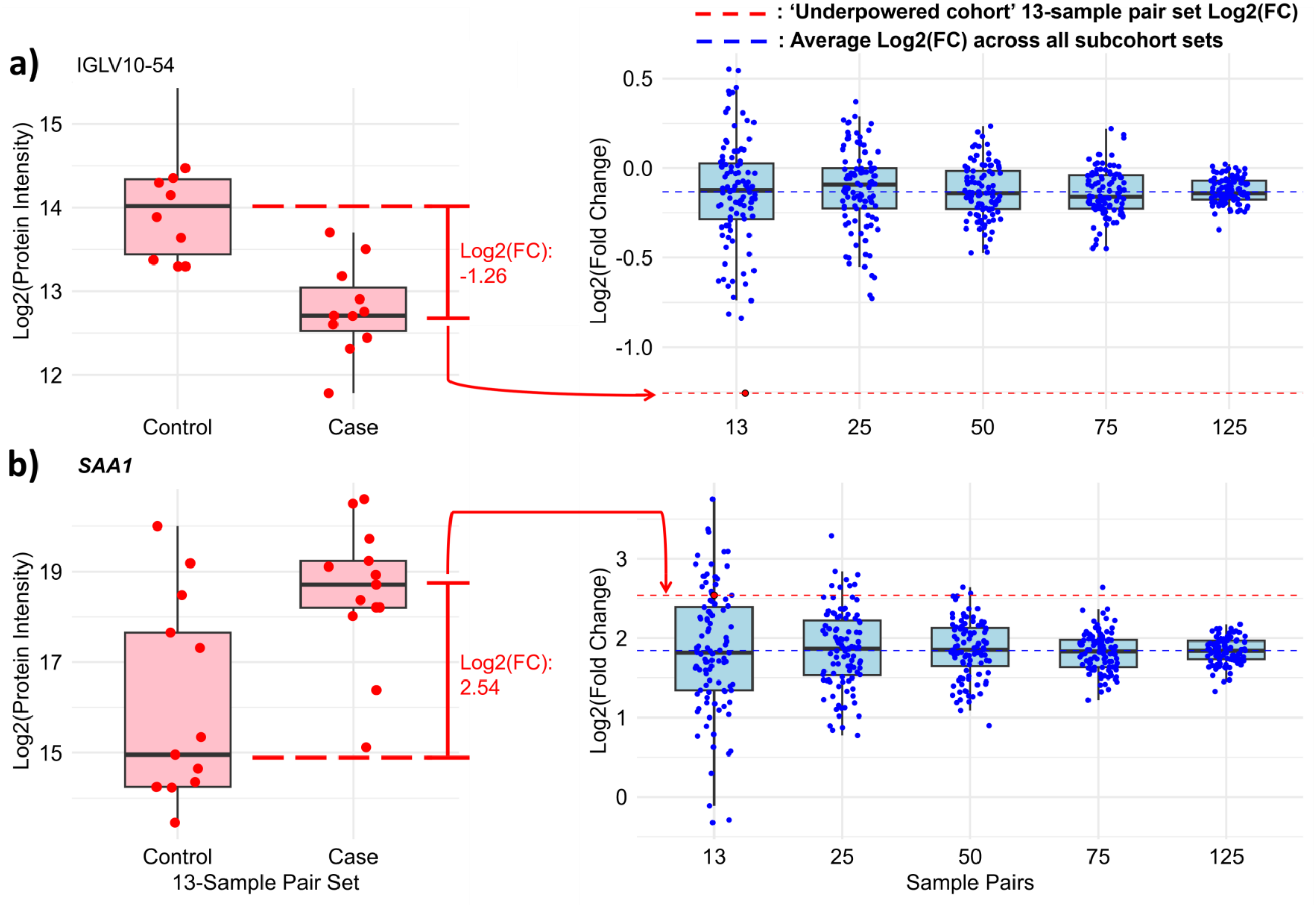
Influence of the Winner’s Curse on Biomarker Candidates: Box-whisker plots displaying the fold change in the ‘underpowered cohort’ 13-sample pair set (lefthand side) between case and control samples. For the same proteins, IGLV10-54 (**a**) and ***SAA1*** (**b**) the righthand side shows the fold change between case and control sample groups for the 100 individual sets in each of the five subcohort sizes. The red dashed line represents the fold change calculated in the 13-sample pair set, with the blue dashed line the average fold change across all individual sets.

Thus, the risk of observing exaggerated fold changes in either direction is higher in the individual 13-sample pair sets. This aspect is shown in **Figure 5** for proteins: IGLV10-54 and ***SAA1*** where the randomly selected 13-sample pair set (**Figure 5**; lefthand side) reveal a large fold change separating the cases from the controls for IGLV10-54 and ***SAA1*** of -1.26 and 2.54, respectively (log2 transformed, **Figure 5**, red dotted line). Conversely, the corresponding ‘true’ log2 fold changes are substantially less pronounced at -0.13 and 1.85, respectively (**Figure 5**; righthand side – blue dotted line). The take-home messages in **Figure 5** are two-fold: Firstly, by increasing the number of sample pairs tested, the individual sets clearly converge towards the ‘true’ fold change, i.e., accurately reflecting the ‘full cohort top ten’ as sampling variance is mitigated. Secondly, even the smallest sample pair size, on average across the hundred sets, accurately reflects the true fold change; however, the observed fold change in a single underpowered set can be off by a factor of more than two.

### Demonstration of the Importance of Sample Size Estimation

We performed a formal sample size calculation to validate our empirical findings. **Table 4** lists the calculated CD effect size and the corresponding recommended number of sample pairs for each ‘full cohort top ten’ biomarker candidate. Here, CD quantifies the magnitude of the difference in protein abundance between our case and control samples. A larger CD value indicates a greater difference between groups, necessitating fewer samples to reliably detect differences. Sample size calculations assumed conventional statistical thresholds (statistical power of 0.8 and α = 5%). This allowed for determination of the theoretical optimal sample size required to detect the observed differences with adequate statistical power, providing a benchmark by which to compare our above-described results. Following the power calculation, the estimated sample pairs calculated for each of the ‘top ten full cohort’ biomarker candidates range between 10 for ***FCGBP*** (rank 5) and 41 for ***HP*** (rank 10) (**Table 4**). The calculated sample pairs support our experimental results described above, with 13 sample pairs almost universally too small a sample cohort size for reliable detection in all but two ‘top ten full cohort’ biomarker candidates (***FCGBP***; 10 samples pairs, and ***IGLV3-10***; 14 sample pairs).

**Table 4:** Theoretical Sample Pairs Required to Conclude Significant Differential Expression:

| **‘Full Cohort’ Biomarker Candidates** |  |  | **‘Underpowered’ Biomarker Candidates** |  |  |
| **Gene** | **CD** | **Theoretical Sample Pairs in ‘Full Cohort’** | **Gene** | **CD (‘Full Cohort’)** | **Theoretical Sample Pairs (in ‘Full Cohort’)** |
|---|---|---|---|---|---|
| ***IGLV3-10*** | 1.11 | 14 | IGLV10-54 | 1.99 (0.16) | 5 (579) |
| ***C9*** | 0.79 | 26 | MYH11 | 1.79 (0.51) | 6 (61) |
| ***SAA1*** | 0.80 | 23 | PIGR | 1.59 (0.37) | 7 (118) |
| ***IGHV5-51*** | 0.90 | 20 | STOM | 3.11 (0.58) | 3 (47) |
| ***FCGBP*** | 1.30 | 10 | CFHR2 | 1.34 (0.49) | 10 (65) |
| ***HP*** | 0.63 | 41 | ***SAA1*** | 1.34 (0.84) | 10 (23) |
| ***IGLV3-27*** | 0.80 | 21 | BTK | 1.44 (0.39) | 9 (105) |
| ***SERPINA4*** | 0.65 | 38 | IGFBP2 | 1.31 (0.08) | 10 (2,224) |
| ***IGLV3-25*** | 0.72 | 31 | CALR | 2.44 (0.27) | 4 (220) |
| ***CD5L*** | 0.66 | 37 | F2 | 1.15 (0.45) | 13 (78) |

The recommended number of sample pairs was also calculated for the ‘underpowered cohort’ biomarker candidates obtained from the randomly selected 13-sample pair set (**Figure 4**) using the fold change values from the 13-sample pair set as well as the complete dataset (**Table 4**). CD was vastly exaggerated in the underpowered set compared to the complete dataset: CD for IGLV10-54 decreased from 1.99 in the 13-sample pair set, which corresponds to a ‘large’ effect, to 0.16 in the complete dataset, indicating minimal differences between sample groups. Inflated effect sizes in the smaller sample cohorts result in the underestimation of the required sample pairs, with IGFBP2 (rank 8) suggested to require as little as 10 sample pairs in the underpowered 13 sample pair set. In contrast, the complete dataset indicates that more than 2,000 sample pairs are necessary for reliable detection. Discrepancies such as these arise from the increased sampling variation in underpowered cohorts, which ultimately hinder biomarker discovery studies.

## Conclusions

In this study, we used a large serum proteomics dataset with 132 cases and 396 age- and sex-matched controls, enabling investigation into the effects of random subsampling of this complete dataset (n = 528), i.e., artificially reducing sample cohort size to 13, 25, 50, 75, or 125 case-control sample pairs. We generated a hundred random sets for each subcohort size, with the respective *p*-value ranks of proteins compared against the top ten most differentially expressed proteins of the complete dataset (our ‘full cohort top ten’ biomarker candidates) (**Figure 1**). For these ‘full cohort top ten’ biomarker candidates, we saw an inverse relationship between average rank and rank deviation compared to subcohort size. Smaller sample pair subcohorts were prone to false positive results, with the smallest, 13-sample pair sets showing an almost complete lack of reproducibility (**Figure 2-5**), against sets of equal (**Figure 4**) and greater size (**Figure 3**). The ‘full cohort top ten’ biomarker candidates identified in our dataset are estimated by formal sample size calculations to require 25-to-50 sample pairs to be reproducibly detected in the top ten of the respective subcohorts (**Table 4**).

The ‘underpowered cohort’ biomarker candidates from the underpowered randomly selected 13-sample pair set) were estimated to require only 5-to-20 sample pairs (**Table 4**) due to the inflated effect sizes, wherein the fold changes and resulting *p*-values were increased by chance, driving false positive results relative to the ‘true’ effect size (i.e., the winner’s curse) (**Figure 5**). Consequently, sample size calculations for the ‘underpowered cohort’ biomarker candidates using the complete dataset revealed that 20-to-2,200 sample pairs were truly required to be reproducibly detected within the ‘full cohort top ten’. Exaggerated artificial effect sizes in the 13-sample pair set were exposed when using the complete dataset for sample size calculation due to the regression towards the ‘true’ effect size as sampling variance is reduced in the larger sample cohort.

This study demonstrates how inappropriately powered cohorts limit the chance of identifying reproducible biomarker candidates. Our results support the application of a ‘rectangular’ biomarker pipeline, starting with at least 25 to 50 sample pairs to generate statistically powerful results, unlike the classical ‘triangular’ approach (18). However, with the increasing availability of high throughput compatible proteomics methodologies, we argue that it is not justifiable any longer to analyze underpowered studies, with the caveat that specific disease prevalences could limit available cohort size.

It should be noted that this analysis was done in the context of biomarker discovery efforts using primary human specimens collected under real life conditions. However, many studies are of different nature. Similarly, when biological insights are of interest derived from bioinformatic analyses of the results, different considerations apply. However, in the context of biomarker discovery studies, the proteomics community must revisit the importance of appropriately powered cohorts and should exercise skepticism if results from underpowered studies are presented.

## Acknowledgments

The authors are thankful to Kenneth Parker and Oliver Schott for insightful discussions and comments during the writing process, and to Annie Wiedmar for assisting in the design and editing of the graphical abstract.

## Declaration of Generative AI and AI-assisted Technologies in the Manuscript Preparation Process

During the preparation of this work the author(s) used Google Gemini to aid in code troubleshooting. After using this tool/service, the author(s) reviewed and edited the content as needed and take(s) full responsibility for the content of the published article.

## Author Contributions

Conceptualization: H.S., and O.K.O.L

Funding Acquisition: H.S., L.E.N., and J.S.

Methodology: O.K.O.L., A.V., L.E.N., A.S.H., and T.B.B.

Supervision: H.S.

Visualization: O.K.O.L., H.S., A.S.H., and T.B.B

Writing – original draft: O.K.O.L., and H.S.

Writing – review and editing: O.K.O.L., H.S., D.N.T., T.B.B., J.R.K., J.S., and A.V.

## Funding and Additional Information

This work was supported by DOD’s Tick-Borne Diseases Research Program – Idea Development Award TB200049 (DOD W81XWH2110499) to LEN and HS.

## Data Availability Statement

Raw mass spectrometry data are available during peer review through the jPOST repository JPST004894 (PXD084720; URL: XXXX; Access key: XXXX).

