## Supplementary Figures for "Proceed with Caution: The Risk of Trying to Derive Insights from Underpowered Proteomics Studies without Further Confirmation"

**Supplementary Information**

**Protein Rank Instability in Small Sample Cohorts**

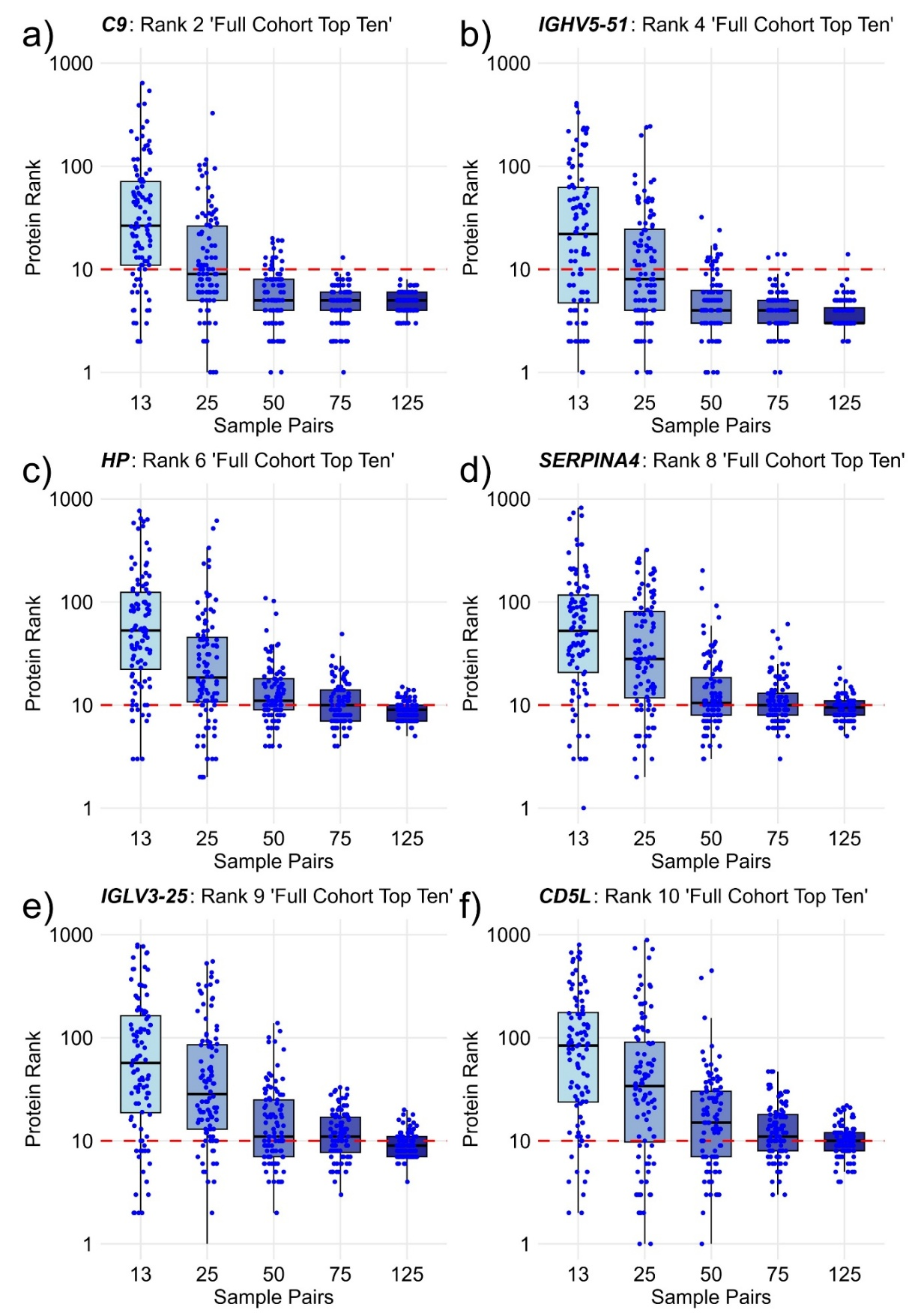

**Figure S1: Effect of Subcohort Size on *p*-value Rank on ‘Full Cohort’ Biomarker Candidates:** Box-whisker plot of the p-value ranks of six ‘top ten full cohort’ biomarker candidates in a hundred sets of five subcohort sizes (13, 25, 50, 75, and 125 sample pairs). The proteins displayed: ***C9*** (rank 2) (**a**), ***IGHV5-51*** (rank 4) (**b**), ***HP*** (rank 6) (**c**), ***SERPINA4*** (rank 8) (**d**), ***IGLV3-25*** (rank 9) (**e**), and ***CD5L*** (rank 10) (**f**) were six of the ten most differently expressed proteins in a serum proteomics dataset (n = 528).

**Small Subcohort Sizes Increase the Risk of False Positives**

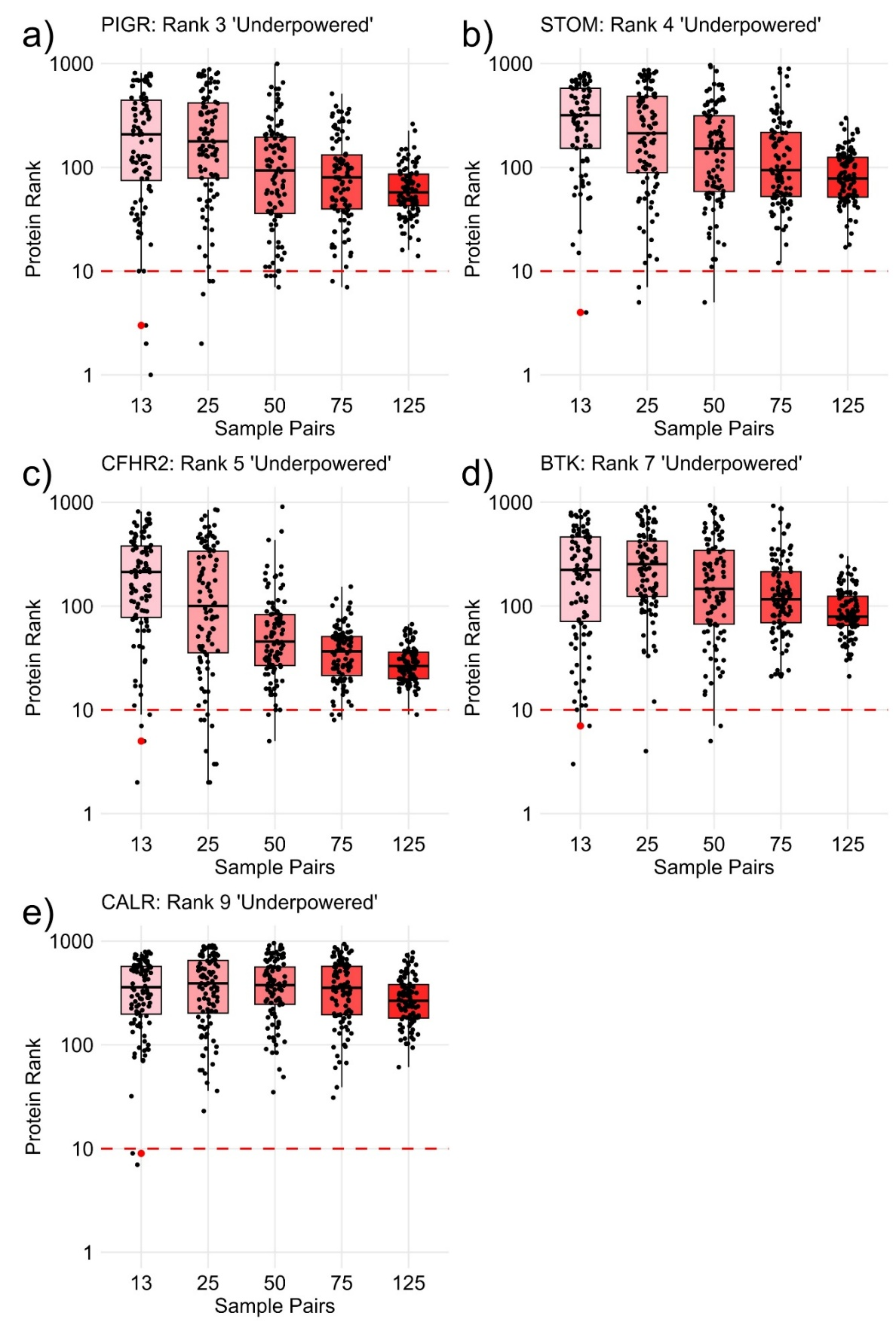

**Figure S2: Rank Reproducibility of Biomarker Candidates Identified in a 13 Sample Pair Set:** Box-whisker plot of the *p*-value ranks of five ‘underpowered cohort’ biomarker candidates in a hundred sets of five subcohort sizes (13, 25, 50, 75, and 125 sample pairs) The proteins displayed: PIGR (rank 3) (**a**), STOM (rank 4) (**b**), CFHR2 (rank 5) (**c**), BTK (rank 7) (**d**), and CALR (rank 9) (**e**) were five of the ten most differentially expressed proteins in a 13-sample pair serum proteomics dataset (n = 26). A red point indicates the rank in the selected 13-sample pair set.
